# Mitochondrial tryparedoxin peroxidase promotes stress adaptation and infectivity in *Trypanosoma cruzi*: Insights from CRISPR/Cas9 generated deficient lines

**DOI:** 10.64898/2026.12.09.772783

**Authors:** Gabriela Specker, Florencia Díaz-Viraqué, Gabriela Libisch, Adriana Parodi-Talice, Damián Estrada, Ramiro Tomasina, Rafael Radi, Carlos Robello, Lucía Piacenza, Ma. Laura Chiribao

## Abstract

*Trypanosoma cruzi*, the causative agent of Chagas disease, encounters diverse environmental stresses throughout its complex life cycle, yet the molecular mechanisms underlying its adaptation remain incompletely understood. Mitochondrial tryparedoxin peroxidase (mTXNPx) has been implicated in redox homeostasis and stress responses, but its precise role in parasite fitness and infectivity remains unclear. Here, we generated mTXNPx-deficient *T. cruzi* lines using CRISPR/Cas9-mediated gene editing and characterized their growth, thermal stress tolerance, and infectivity. Partial loss of mTXNPx affected parasite growth, enhanced susceptibility to nifurtimox, diminished recovery from thermal stress, and diminished intracellular replication and infectivity both *in vitro* and *in vivo*. Transcriptomic analyses revealed that mTXNPx modulates mitochondrial proteostasis and stress-responsive pathways. Together, these findings indicate that mTXNPx plays a broader role than its canonical antioxidant function, contributing to mitochondrial homeostasis and promoting parasite fitness, including stress adaptation and infectivity

**Author Summary:** *Trypanosoma cruzi*, the causative agent of Chagas disease, must adapt to different environmental conditions throughout its life cycle to establish a successful infection. Among the proteins involved in stress responses, peroxiredoxins play an important role in protecting cells against oxidative stress. Beyond their antioxidant activity, these proteins have also been shown to function as molecular chaperones. In this study, we investigated the contribution of mitochondrial tryparedoxin peroxidase (mTXNPx) to parasite stress adaptation using mTXNPx deficient lines. We found that mTXNPx contributes to parasite resistance to nifurtimox, a drug used to treat Chagas disease, and to adaptation to severe heat shock. Parasites with reduced mTXNPx expression were more sensitive to heat shock and displayed an altered transcriptomic response to thermal stress. Furthermore, heat shock induced an increase in mTXNPx mRNA levels and promoted the redistribution of the protein within the parasite. Finally, partial loss of mTXNPx impaired parasite infectivity both *in vitro* and *in vivo*. Together, our findings highlight the importance of mTXNPx in parasite stress adaptation and infectivity, supporting a broader biological role for this protein beyond peroxide detoxification.

## 1 Introduction

Chagas disease, caused by the protozoan parasite *Trypanosoma cruzi*, remains the most important parasitic disease in Latin America and a major cause of chronic cardiomyopathy in endemic regions [1]. *T. cruzi* has a complex life cycle, involving two hosts and four main stages: replicative amastigotes and epimastigotes, as well as highly infective blood and metacyclic trypomastigotes. In addition, numerous intermediate forms throughout the cycle have been described [2,3]. Throughout its life cycle, *T. cruzi* encounters abrupt changes in environmental conditions, including variations in nutrient availability, pH, temperature, osmolarity, and oxidative stress. These changes not only induce stress in the parasite but also act as triggers for differentiation processes. For example, nutritional stress induces metacyclogenesis [4], acidic pH triggers amastigogenesis [5], and both nitric oxide [6] and hydrogen peroxide [7] have been reported to contribute to these differentiation processes.

Despite the importance of stress response signaling in establishing infection, the molecular mechanisms that sense, integrate, and transduce these stress signals remain incompletely understood.

During its life cycle, *T. cruzi* must cope with substantial temperature shifts, from the insect vector environment, around 26 °C, to mammalian host temperatures of 37 °C or higher. Experimental heat-shock studies commonly expose epimastigotes to febrile-range temperatures, including 41 °C [8]. Following heat shock, total mRNA levels decrease, global protein synthesis is interrupted, and stress granules involved in mRNA degradation or stabilization are formed [9]. In *T. brucei*, accumulation of HSP70 after heat shock depends in part on mRNA turnover, with the zinc finger protein ZC3H11 binding the 3′ UTR of HSP70 mRNA to stabilize the transcript and enhance HSP70 expression [10]. In *T. cruzi*, heat shock induces nucleolar accumulation of mRNAs; however, HSP70 mRNA bypasses this accumulation, and during stress, both UTRs are required for transcript stabilization [11,12]. Proteomic analyses in *T. cruzi* epimastigotes have shown that heat shock induces a global response characterized by increased expression of proteins involved in oxidative stress response, protein homeostasis, and other processes beyond the well-known heat shock proteins [13]. Genetic evidence linking heat-shock-associated proteins to parasite fitness is particularly strong in *L. braziliensis*, where null mutants of HSP100 and HSP23 reveal stage-specific requirements for intracellular survival, virulence, and thermotolerance [14].

Kinetoplastids possess a distinctive antioxidant network based on trypanothione, in contrast to the canonical glutathione/glutathione reductase system of their mammalian hosts. This pathway involves trypanothione reductase, tryparedoxins, and tryparedoxin-dependent peroxidases, which together maintain thiol redox homeostasis and detoxify hydroperoxides [15,16]. Genetic depletion studies have shown that trypanothione reductase is essential for *T. brucei* and *Leishmania* growth, resistance to hydrogen peroxide, and virulence in mice, highlighting the biological relevance of this pathway [17,18]. Within this cascade, tryparedoxin peroxidases (TXNPx) reduce hydrogen peroxide, peroxynitrite, and organic hydroperoxides [19], but growing evidence suggests these enzymes may also perform non-canonical functions beyond peroxide detoxification. In recent decades, peroxiredoxins have emerged as multifunctional proteins involved in cellular defense, signaling, protein folding, cell death regulation, metabolism, and immunomodulation [20,21]. While most of these functions have been described in mammalian peroxiredoxins, much less is known about the diverse roles of these enzymes in protozoan parasites.

Beyond peroxide detoxification, tryparedoxin peroxidases have been linked to parasite virulence and host-parasite interactions. In *T. cruzi*, cytosolic TXNPx (cTXNPx) combines efficient peroxide/peroxynitrite detoxification [19,22] with chaperone-like activity [23], and parasites overexpressing this isoform display increased infectivity *in vitro* and *in vivo* [24,25]. Moreover, cTXNPx can be secreted by epimastigotes and trypomastigotes, internalized by host cells, and act as a paracrine virulence factor by inducing proliferative and pro-inflammatory responses and increasing host-cell susceptibility to infection [26,27]. In *Leishmania infantum*, cytosolic peroxiredoxins cPRX1 and cPRX2 contribute to resistance against exogenous H₂O₂ and act as redox-sensitive proteins; however, genetic disruption of both enzymes showed that they are dispensable for macrophage respiratory burst resistance, amastigote differentiation and initiation of infection *in vivo* [28]. Thus, studies on cytosolic peroxiredoxins have expanded their functions beyond antioxidant defense, but the specific contribution of the mitochondrial isoform to *T. cruzi* stress adaptation and infectivity remains largely unresolved.

Mitochondrial tryparedoxin peroxidase (mTXNPx) has been less extensively characterized, but evidence from *Leishmania* and *T. brucei* suggests that this isoform may participate in thermotolerance, mitochondrial homeostasis, and parasite virulence [29,30]. In *Leishmania*, mTXNPx-deficient parasites are less infective, and this avirulent phenotype is not related to its peroxidase activity but rather to its chaperone activity [29]. In *T. brucei*, RNA interference studies have shown that while mitochondrial peroxiredoxin is not required for growth under basal conditions, it is crucial during heat stress and for maintaining mitochondrial function in the procyclic stage [30].

In *T. cruzi*, mTXNPx overexpression has been shown to protect the parasite from endogenous peroxynitrite and to increase its ability to survive and proliferate in macrophages and non-phagocytic cells [22,24,31]. Furthermore, the expression of this enzyme increases during metacyclogenesis, which is associated with adaptation for infection of the mammalian host [32–34]. Besides its canonical peroxidase function, mTXNPx exhibits chaperone activity *in vitro*, both as a recombinant protein and in parasites overexpressing the enzyme [31,35]. Furthermore, mTXNPx overexpression protects parasites against nifurtimox toxicity, indicating that this isoform contributes not only to peroxide metabolism but also to broader stress tolerance mechanisms [31].

These observations support a broader view of parasite peroxiredoxins as multifunctional proteins; however, the specific role of the mitochondrial isoform in stress adaptation and infectivity in *T. cruzi* remains poorly understood.

In this context, we hypothesized that the partial loss of mTXNPx would compromise parasite fitness, understood as the ability of *T. cruzi* to proliferate, cope with stress, and establish an infection within the host. To test this hypothesis, we generated mTXNPx-deficient lines using CRISPR/Cas9-based genome editing and employed a comprehensive approach, including stress phenotyping, subcellular localization analysis, transcriptomics and infectivity studies.

## 2. Results

### 2.1 Generation and characterization of *mTXNPx* knock-out clones

To generate mTXNPx-deficient parasites, *Trypanosoma cruzi* Dm28c epimastigotes were subjected to CRISPR/Cas9-mediated gene editing using ribonucleoprotein (RNP) complexes targeting the *mTXNPx* coding sequence. Sequential transfection with donor DNA cassettes encoding blasticidin-S (*bsd*) and puromycin (*pac*) resistance genes, followed by drug selection, yielded double-resistant parasites that were cloned by single-cell deposition. PCR analysis of 50 clones revealed that none had undergone complete deletion of the *mTXNPx* locus, despite successful integration of both resistance cassettes. Ten clones were further analyzed by Western blot, and three clones (clone 5, B16, and B18) were selected for downstream characterization based on the insertion of blasticidin (*bsd*) and puromycin (*pac*) resistance cassette downstream the 5’UTR of *mTXNPx* (Fig 1A) and a ∼50% reduction in mTXNPx protein and mRNA (Fig 1B) compared to wild-type (WT) parasites. Although these clones are not classical heterozygotes from a genotypic standpoint, they will be referred to as *mTXNPx*⁺/⁻ due to the 50% reduction in both gene and protein expression. Analysis of growth under standard culture conditions revealed that the *mTXNPx*⁺/⁻ clones B16 and B18 displayed significantly lower growth rate constants (k) compared to WT parasites (WT: 0.1399 ± 0.105 day⁻¹; B16: 0.1133 ± 0.091 day⁻¹*, B18: 0.1172 ± 0.101 day⁻¹*), whereas clone 5 showed no statistically significant differences (0.1255 ± 0.099 day⁻¹ns) (Fig 1C, Supplementary Table S2)

**Figure 1.**
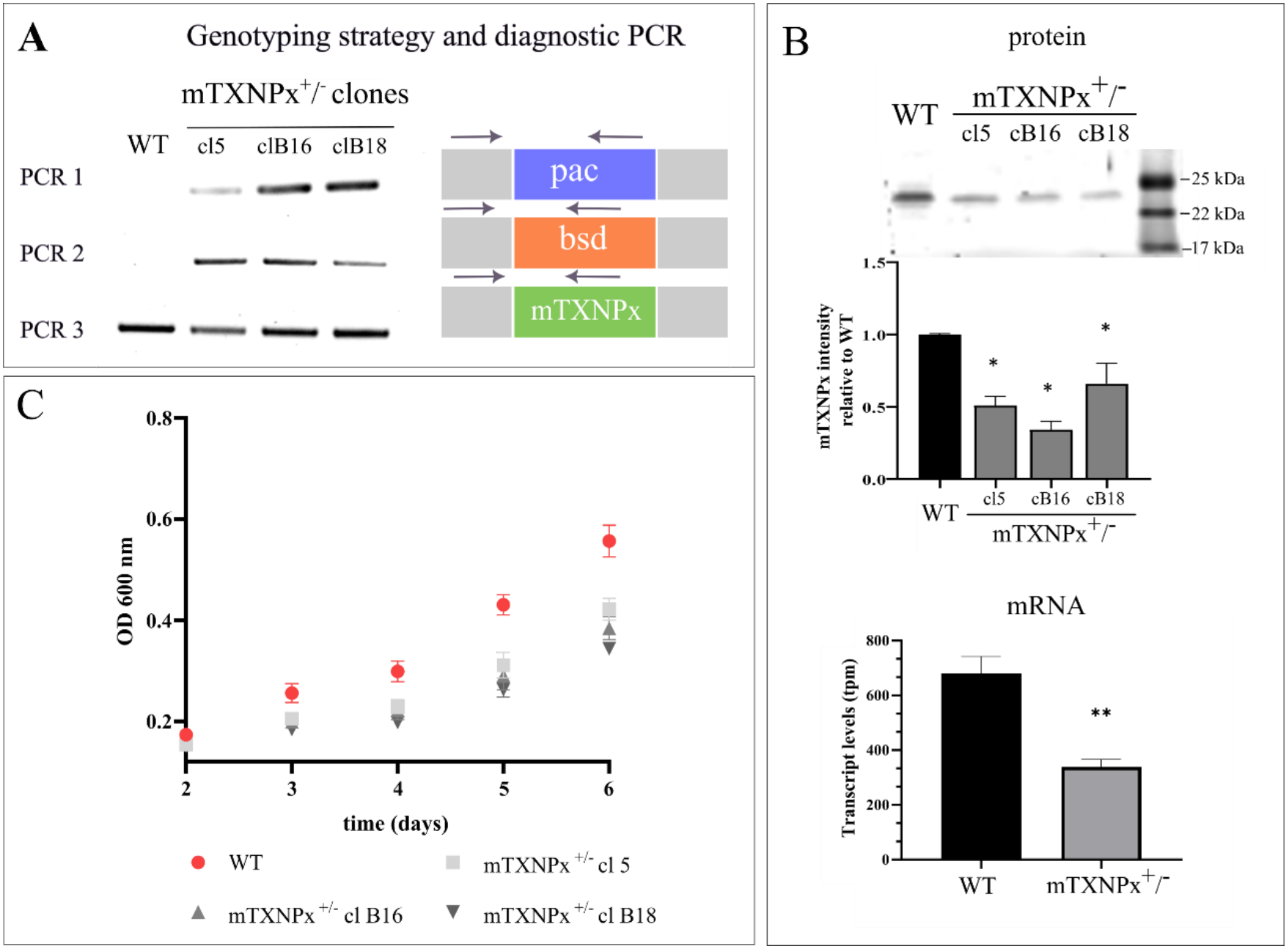
Molecular and phenotypic characterization of *mTXNPx*⁺/⁻ clones. (A) Genotyping of WT parasites and selected *mTXNPx*⁺/⁻ clones by diagnostic PCR. Genomic DNA was amplified using a 5′ UTR forward primer in combination with reverse primers specific for the puromycin resistance cassette (*pac*), the blasticidin-S resistance cassette (*bsd*), or the *mTXNPx* coding sequence, confirming correct cassette integration and retention of one endogenous allele. Schematic representations of the WT locus and edited alleles are shown on the right. (B) Top: Western blot analysis of mTXNPx protein levels using a specific anti-mTXNPx antibody in WT and *mTXNPx*⁺/⁻ clones. Protein abundance was quantified relative to tubulin as a loading control and normalized to WT levels. Bars represent mean ± SEM. Statistical significance was determined by one-way ANOVA followed by Dunnett’s post hoc test. *p < 0.05 compared to WT. Bottom: Quantification of mTXNPx transcript levels measured by RNA-seq (transcripts per million, TPM) comparing WT and *mTXNPx*⁺/⁻ parasites. Statistical significance is indicated (*p < 0.05; **p < 0.01). (C) Growth analysis of WT and *mTXNPx*⁺/⁻ clones. Parasites were cultured under standard conditions, and cell density was monitored over time by measuring optical density at 600 nm (OD_600_). The growth rate constant (k, day⁻¹) of each curve is shown in Supplementary Table S2

### 2.2 Partial mTXNPx loss increases susceptibility to nifurtimox

Previous studies have linked mTXNPx to protection against nifurtimox, as parasites overexpressing this enzyme display increased resistance to the drug, likely associated with its chaperone activity [31]. To further investigate the role of mTXNPx in nifurtimox resistance, we evaluated the growth of mTXNPx-deficient parasites in the presence of 7 µM nifurtimox. Consistent with these findings, mTXNPx deficient clones showed increased susceptibility to the drug, exhibiting reduced growth compared to the WT line, consistent with a protective role of mTXNPx against drug-induced stress (Fig. 2).

**Figure 2.**
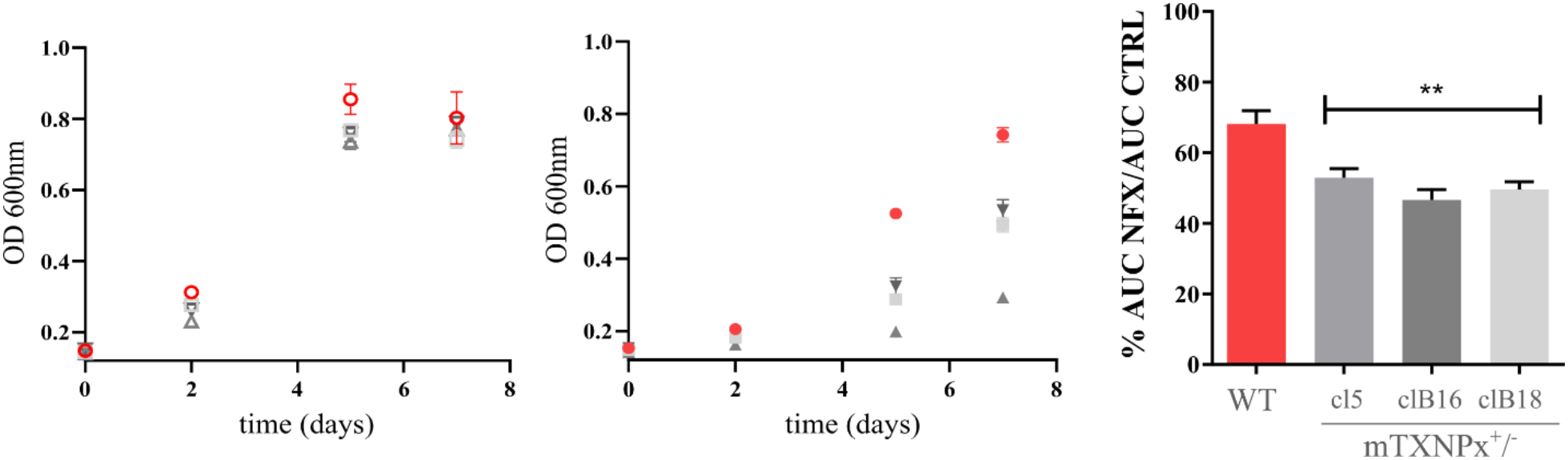
nifurtimox susceptibility in *mTXNPx*⁺/⁻ clones. (A) Growth curves of WT and independent *mTXNPx*^+^/^-^ clones cultured in the absence or presence of 7 µM nifurtimox. Solid symbols indicate NFX-treated cultures, whereas empty symbols indicate untreated controls. WT is shown in red and *mTXNPx*^+^/^−^ clones in gray shades. (B) Area under the growth curve for NFX-treated cultures expressed as a percentage of the corresponding untreated control from 3 biological replicates. Statistical significance was determined by one-way ANOVA. Data are shown as mean ± SD. **p < 0.001

### 2.3 mTXNPx deficiency compromises *T. cruzi* infectivity

To investigate the contribution of mTXNPx to the intracellular stage of the *T. cruzi* life cycle, comparative infection assays were performed in epithelial cells using cell-derived trypomastigotes from *mTXNPx*⁺/⁻ clones and WT parasites. Cells infected with *mTXNPx*^+^/^−^ parasites showed a significant reduction in intracellular parasite burden, with an approximately 50% decrease in the number of amastigotes per infected cell compared with cells infected with WT parasites (Fig. 3A). These results indicate that partial depletion of mTXNPx impairs the establishment and/or proliferation of intracellular amastigotes.

**Figure 3.**
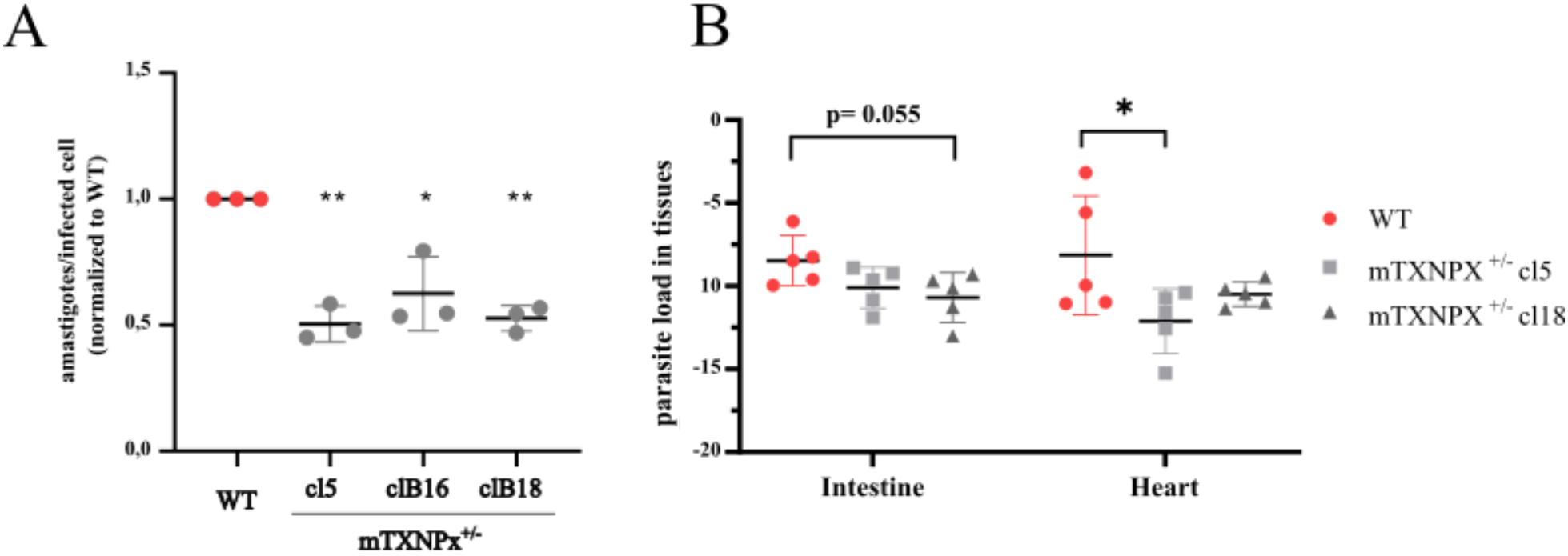
Infectivity of mTXNPx-deficient parasites. **(A)** Infection of VERO cells by WT and *mTXNPx*^+^/^-^ clones. Data were normalized to the WT mean of each independent experiment (WT = 1) to account for inter-experimental variability. Each dot represents one independent experiment (n = 3), and bars indicate mean ± SD. Differences relative to WT were evaluated using a one-sample t-test against a theoretical mean of 1. *p < 0.05, **p < 0.01. (B) Parasite burden in intestine and heart tissues was determined by qPCR amplification of T. cruzi satellite DNA normalized to mouse GAPDH. Data are expressed as −ΔCt (TCZ − GAPDH). Each dot represents one animal, and bars indicate mean ± SEM. Statistical significance was assessed separately for each tissue by one-way ANOVA followed by Dunnett’s multiple comparison test versus WT (*p < 0.05).

The contribution of mTXNPx to infection in the mammalian host was subsequently evaluated in a mouse model. Infection progression was assessed by monitoring bloodstream parasitemia and quantifying parasite burden in heart and intestinal tissues. Mice infected with WT parasites or the *mTXNPx*^+^/^−^ clone 5 displayed two parasitemia peaks, at approximately 7 and 18 days post-infection, whereas mice infected with the *mTXNPx*^+^/^−^ clone B18 exhibited a single detectable peak at approximately day 18. Parasitemia levels in mice infected with clone 5 were slightly lower than those observed in the WT-infected group, although the overall profiles were similar. The Cl5 mutant showed a trend toward reduced cumulative parasitemia, as reflected by a lower area under the curve compared with WT parasites, although this difference did not reach statistical significance (Supplementary Figure S1).

Tissue parasite burden was quantified by real-time PCR using *Tc*TCZ primers targeting the repetitive nuclear satellite DNA of *T. cruzi* [36]. Overall, animals infected with *mTXNPx*^+^/^−^ parasites showed lower tissue parasite burdens than those infected with WT parasites. In the intestine, infection with clone 5 resulted in a lower parasite burden than WT infection, although the difference did not reach statistical significance (P = 0.055). In heart tissue, mice infected with clone B18 showed a significantly lower parasite burden than WT-infected animals (Fig. 3B). Together, these findings suggest that diminished mTXNPx expression compromises parasite fitness during mammalian infection, resulting in diminished intracellular parasite burden *in vitro* and reduced tissue colonization *in vivo*.

### 2.4 Diminished mTXNPx levels impair *T. cruzi* adaptation to thermal stress

To evaluate whether mTXNPx is involved in heat shock response, we first evaluate changes in mTXNPx transcript abundance in epimastigotes exposed to thermal stress at 42 °C. Figure 4A shows that both in WT and edited parasites, mTXNPx mRNA levels were 2-fold induced, suggesting that mTXNPx is responsive to thermal stress in *T. cruzi*. We next evaluate the effect of severe thermal stress on mTXNPx-deficient parasites, WT epimastigotes and three independent *mTXNPx*^+^/^-^ clones that were incubated at 28 °C or 42 °C (severe thermal stress) for 90 minutes, after which parasite recovery and proliferation were monitored by growth curves. WT parasites exposed to 42 °C showed a transient delay in proliferation but eventually reached densities comparable to those of parasites maintained at 28 °C. In contrast, all *mTXNPx*⁺/⁻ clones exhibited a more pronounced growth defect after heat shock and reached lower parasite densities by day 10 (Fig. 4B). These findings indicate that reduced mTXNPx expression impairs parasite recovery and proliferation following severe thermal stress. We also examined the intracellular localization of mTXNPx in WT parasites exposed to thermal stress at 42 °C. Under these conditions, mTXNPx showed a pronounced redistribution, accumulating near the kinetoplast in contrast to the classical tubular distribution along the cell observed at 28 °C (Fig. 4C). The proportion of parasites exhibiting this relocalization increased progressively with heat exposure duration, reaching nearly 70% of the population at 42 °C. In contrast, the mitochondrial superoxide dismutase (SOD A) did not exhibit a comparable redistribution under the same thermal stress conditions (Supplementary Fig. S2).

**Figure 4.**
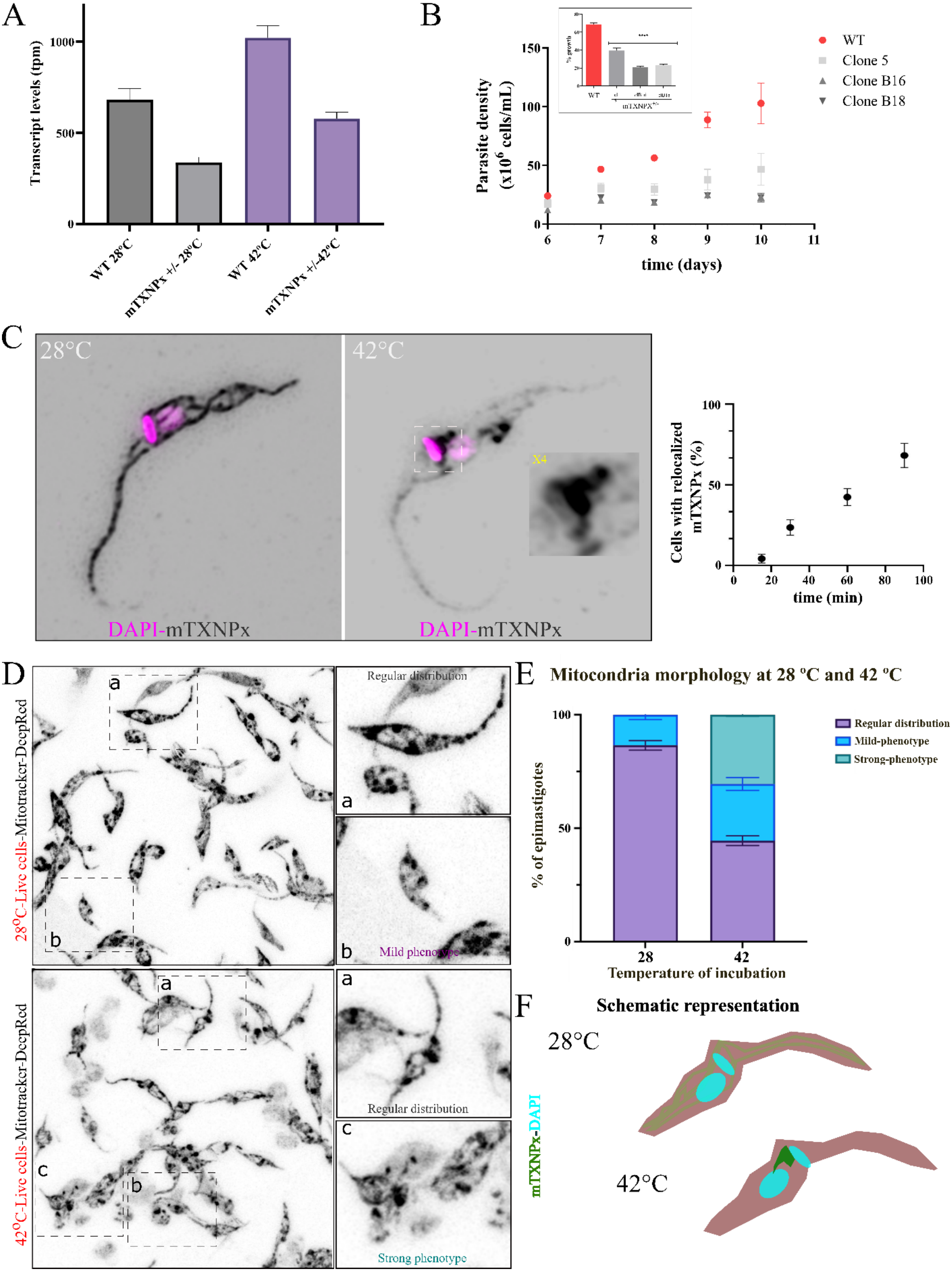
mTXNPx involvement in the response of *Trypanosoma cruzi* epimastigotes to thermal stress. (A) Relative abundance of mTXNPx transcripts in WT parasites and *mTXNPx*⁺/⁻ clones maintained at 28 °C or exposed to 42 °C for 90 min. Transcript abundance is expressed as transcripts per million (TPM). Bars represent mean ± SEM. (B) Growth curves of WT parasites and *mTXNPx*^+^/^-^ clones following heat shock at 42 °C for 90 min. Parasite density was determined during recovery at 28 °C. d subsequently cultured at 28 °C. Growth curves are expressed as parasite density (×10⁶ parasites/mL). The inset shows relative growth, calculated as the percentage of the area under the curve (AUC) at 42 °C relative to the AUC at 28 °C. AUC values were compared by ordinary one-way ANOVA followed by Dunnett’s multiple-comparisons test versus WT; ***P < 0.001. (C) Representative immunofluorescence images showing mTXNPx distribution in epimastigotes maintained at 28 °C or exposed to 42 °C for 90 min. mTXNPx is shown in grayscale and DAPI in magenta. The graph shows the percentage of parasites displaying focal or delocalized mTXNPx staining at the indicated recovery times. Bars represent mean ± SEM from 2 independent experiments. (D) Representative images of MitoTracker-stained live epimastigotes maintained at 28 °C or exposed to 42 °C for 90 min. Parasites were classified according to their mitochondrial staining pattern as regular distribution, mild alteration or strong alteration. Images were acquired and processed using identical conditions. (E) Quantification of MitoTracker distribution patterns at 28 °C and following thermal stress at 42 °C. Stacked bars indicate the percentage of parasites assigned to each category. Data were obtained from 2 independent experiments. (F) Schematic representation of the spatial patterns of mTXNPx and DNA observed in epimastigotes maintained at 28 °C or exposed to 42 °C.

To assess whether thermal stress was associated with changes in the mitochondrial staining pattern, live epimastigotes were labeled with MitoTracker Deep Red after incubation at either 28 °C or 42 °C for 1 h. At 28 °C, most parasites displayed a continuous and relatively homogeneous MitoTracker signal along the single mitochondrial network. In contrast, exposure to 42 °C increased the proportion of parasites showing an altered staining pattern, characterized by heterogeneous fluorescence and the appearance of intense focal or granular accumulations (Fig. 4D). Based on these features, parasites were classified as displaying a regular distribution, a mild alteration, or a strong alteration of the MitoTracker pattern. Quantification showed a reduction in the proportion of parasites with a regular mitochondrial staining pattern and a concomitant increase in the mild and strong alteration categories following thermal stress (Fig. 4E). This change was accompanied by the focal redistribution of mTXNPx toward a restricted region close to the kinetoplast. The mTXNPx-enriched region was spatially associated with the altered mitochondrial staining pattern observed at 42 °C, as summarized in the schematic representation shown in Fig. 4F. These observations suggest that mTXNPx redistribution occurs in the context of a broader alteration of mitochondrial organization during thermal stress.

### 2.5. Transcriptomic response to severe thermal stress in WT and mTXNPx partial knockout parasites

To assess basal transcriptional differences between WT parasites and independently derived mTXNPx deficient clones (B16 and B18), we performed RNA-seq analysis under standard growth conditions (28 °C). Only a limited number of genes were differentially expressed in the mutant parasites relative to WT, with 21 and 33 DEGs identified in B16 and B18, respectively, the majority of which were downregulated. Among these, 13 genes were consistently differentially expressed in both independent clones. The magnitude of their expression changes was highly concordant between B16 and B18 (Pearson r = 0.97, P < 0.0001), indicating that these genes define a reproducible basal transcriptional signature associated with diminished mTXNPx expression rather than stochastic clone-specific variation (Fig. 5). In contrast, B18 displayed an additional set of DEGs that was not observed in B16, suggesting the presence of clone-specific transcriptional changes (Supplementary Table S3). Notably, reduced mTXNPx expression was not accompanied by significant changes in the transcript levels of other components of the enzymatic antioxidant system.

**Figure 5.**
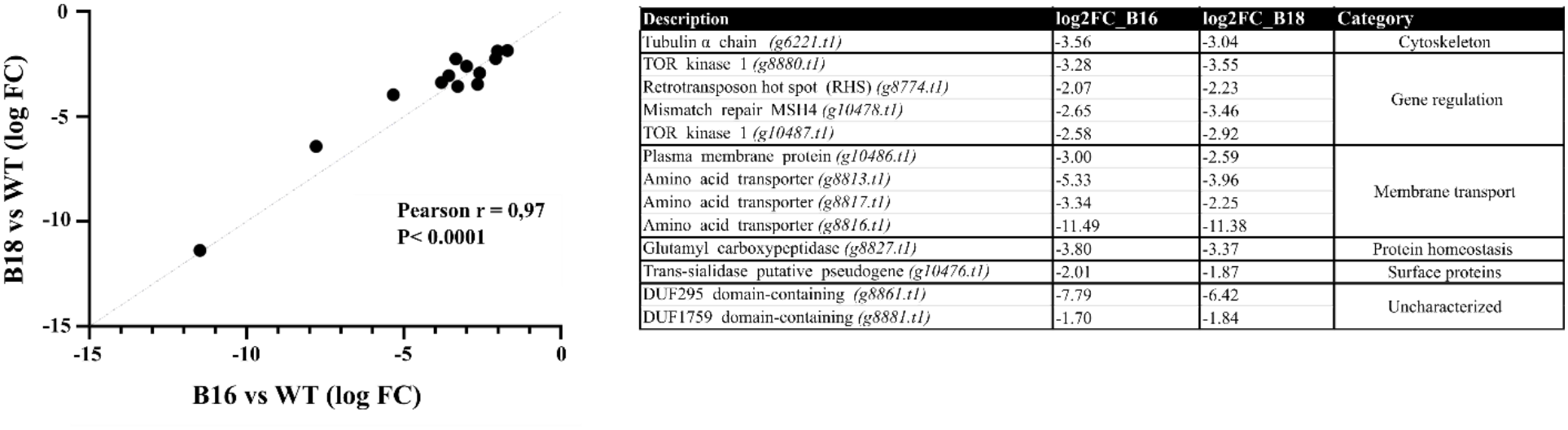
Basal transcriptional signature associated with mTXNPx expression in *T. cruzi*. **(A)** Correlation analysis of the log₂ fold changes (log₂FC) of the 13 genes differentially expressed in both independently derived *mTXNPx*^+^/^-^ clones (B16 and B18) relative to WT parasites under basal growth conditions (28 °C). Each dot represents one gene. The dashed line indicates the identity line (y = x). Pearson correlation analysis revealed a high concordance between the two independent clones (r = 0.97, *P* < 0.0001). **(B)** Functional classification of the 13 shared differentially expressed genes. Genes are grouped according to their predicted biological function and their corresponding log₂FC values in B16 and B18 are shown.

The shared DEGs were predominantly associated with membrane transport (three amino acid transporters and a conserved plasma membrane protein), gene regulation and genome maintenance (proteins annotated as TOR kinase-like proteins, MSH4 and RHS), protein homeostasis (glutamyl carboxypeptidase), cytoskeleton (α-tubulin), and parasite surface components (trans-sialidase pseudogene), together with two proteins of unknown function. Notably, all shared DEGs were downregulated in both independent mutant clones.

While the basal transcriptional signature linked to decreased mTXNPx expression remained restricted and remarkably consistent across independent clones, we hypothesized that the functional relevance of mTXNPx would become more evident under environmental stress. Consequently, we investigated the transcriptomic profile following exposure to thermal stress at 42 °C. This severe heat shock triggered a global cellular reorganization across all lines, involving approximately 3,000 differentially expressed genes (DEGs), with nearly 40% upregulated and 60% showing repressed transcript abundance.

To identify transcriptional changes associated with diminished mTXNPx expression during heat stress, we compared the transcriptional response to heat shock (42 °C versus 28 °C) within each cell line. We initially identified genes that were differentially expressed in both mutant clones but did not reach the DEG threshold in WT parasites, providing a first approximation of transcripts preferentially altered in *mTXNPx*^+^/^-^ parasites during thermal stress. This analysis resulted in a set of 492 genes statistically altered in mTXNPx-deficient parasites (Supplementary Table S4). This gene set serves as a proxy for the transcriptional response associated with mTXNPx deficiency under thermal stress. Figure 6 presents a heatmap of the most significantly altered genes, showing that samples cluster primarily by temperature (28 °C vs 42 °C), with separation between WT and *mTXNPx*⁺/⁻ lines evident only at 42 °C. This indicates that, while transcriptomic profiles are similar under basal conditions, the response to heat stress differs between WT and mutant clones. Notably, heat shock induced transcriptional remodeling was more pronounced in *mTXNPx*⁺/⁻ clones than in WT parasites, although the overall response pattern was conserved. Functional classification revealed that nearly 20% of clone-specific heat-responsive genes were associated with protein homeostasis (including translation-associated proteins, chaperones, proteasome components, and proteases), while approximately 15% were involved in genome and RNA regulation. Surface and virulence-associated factors were also more prevalent among heat-responsive genes in mutant clones. Together, these findings indicate that mTXNPx-deficient parasites undergo a broader transcriptional response to heat shock, impacting proteostasis, genome/RNA regulation, membrane-associated functions, signaling, and metabolism.

**Figure 6.**
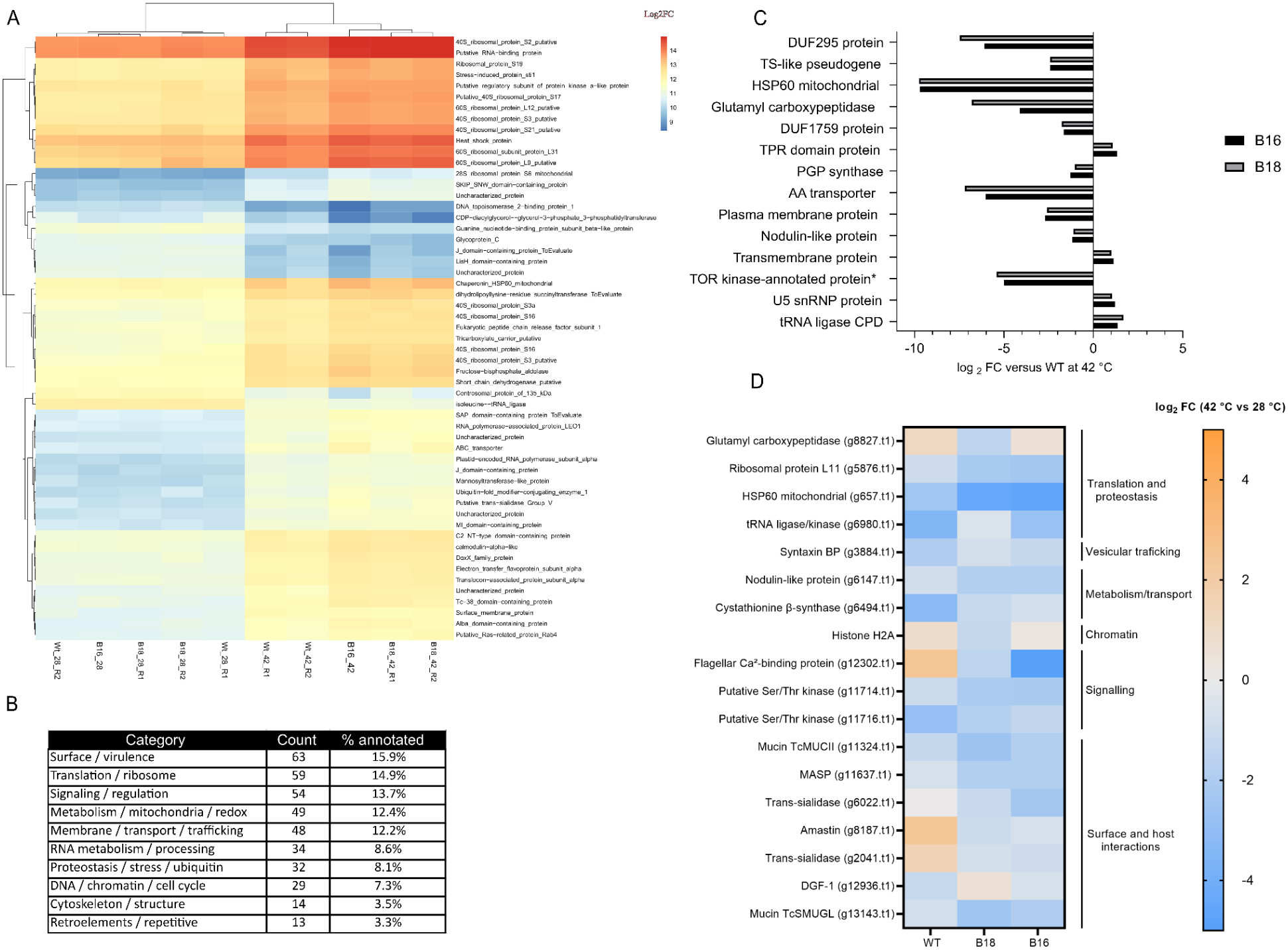
Transcriptional response of *mTXNPx*⁺/⁻ clones to heat stress. (A) Heatmap of the most significantly differentially expressed genes identified in *mTXNPx*⁺/⁻ clones (B16 and B18) after heat shock (42 °C) compared to control temperature (28 °C) and absent in WT parasites. Gene expression levels are shown as normalized counts. (B) Functional classification of only the annotated differentially expressed genes identified in *mTXNPx*⁺/⁻ clones following heat shock and not detected in WT parasites. Values indicate the number and percentage of DEG genes within each functional category. (C) Differentially expressed genes in *mTXNPx*⁺/⁻ clones compared with WT parasites at 42 °C. **(D)** Genotype × temperature interaction analysis. Heatmap showing selected genes with differential responses to heat stress among WT and *mTXNPx*^+^/^−^ clones B18 and B16. Values represent log₂ fold changes at 42 °C relative to 28 °C for each genotype. Genes are grouped according to their main functional categories, including translation and proteostasis, vesicular trafficking, metabolism/transport, chromatin, signalling, and surface/host interaction proteins.

We further analyzed DEGs at 42 °C by comparing each mTXNPx-deficient clone with the WT line. The corresponding gene lists are presented in Supplementary Table S5, where DEGs were manually classified into the putative functional categories. Considering genes that were differentially expressed in both mutant clones as the most robust changes, we found that the mitochondrial chaperonin HSP60, involved in mitochondrial protein folding, was strongly downregulated, showing an approximate 838-fold reduction. In addition, two genes encoding putative amino acid transporters, together with a glutamyl carboxypeptidase, were markedly repressed in the mutant clones, suggesting altered amino acid transport and peptide processing. A nodulin-like domain-containing protein was also repressed in both mutant clones, further supporting alterations in membrane-associated solute transport or nutrient uptake. Interestingly, a gene encoding CDP-diacylglycerol:glycerol-3-phosphate 3-phosphatidyltransferase, an enzyme involved in phosphatidylglycerol and cardiolipin biosynthesis, was also downregulated. In contrast to the strongly repressed mitochondrial and nutrient-related genes, a small set of genes was consistently induced in both mutant clones. These included a putative spliceosomal U5 snRNP-specific protein, a TPR-repeat-containing protein, and a tRNA ligase CPD domain-containing protein, as well as one uncharacterized protein and one non-annotated transcript (Fig. 6). This pattern points to the induction of selected genes associated with RNA maturation/splicing, protein–protein interaction modules, and tRNA-related metabolism in mTXNPx-deficient parasites. Besides the shared response between lines, clone specific DEGs suggest clone specific adaptive response, involving signaling, genome organization, metabolism, and redox homeostasis (Supplementary table S5).

Genotype × temperature interaction analysis allowed us to identify genes whose response to heat shock differed between cell lines. As shown in Figure 6D, several genes that were induced in WT parasites following heat shock were instead downregulated in the *mTXNPx*^+^/^−^ clones, including flagellar Ca²⁺-binding protein, amastin, trans-sialidase (TS), and glutamyl carboxypeptidase. These opposite responses suggest that specific components of the heat-shock-associated transcriptomic response are altered in mTXNPx-deficient parasites. Other genes changed in the same direction in WT and edited parasites, but the magnitude of the response was either attenuated or exacerbated. For example, the mitochondrial chaperone HSP60 was downregulated following heat shock in WT parasites, and this decrease was more pronounced in the *mTXNPx*^+^/^−^ clones, indicating that mTXNPx deficiency accentuates the heat-shock-associated reduction in HSP60 transcript abundance. A more detailed summary of genotype × temperature interaction pattern is provided in Supplementary Figure S5.

## 3. Discussion

Recent advances in *T. cruzi* genome editing have greatly facilitated functional studies of parasite proteins. Here, we generated Dm28c lines carrying a partial deletion of the gene encoding mTXNPx. Although differences among available Dm28c genome assemblies [37,38] initially complicated the interpretation of the locus, analysis of the most recent telomere-to-telomere (T2T) assembly [39] supports the presence of a single-copy *mTXNPx* gene. Thus, the recovery of viable *mTXNPx*^+^/^−^ parasites, together with our inability to obtain complete knockout lines, suggests that complete loss of mTXNPx may be poorly tolerated or incompatible with parasite viability. One possibility is that parasites carrying additional copies of *mTXNPx*, arising from aneuploidy or copy number variation, were selectively enriched during drug selection. Alternatively, selective pressure may have promoted the generation or retention of an additional gene copy. Regardless of the underlying mechanism, these observations suggest that maintenance of mTXNPx expression confers a selective advantage and points to essential or non-redundant functions for this protein in parasite fitness. However, additional approaches will be required to determine whether mTXNPx is essential for parasite viability. This is consistent with observations in *T. brucei*, where mitochondrial peroxiredoxin is required for normal proliferation, morphology, and mitochondrial function in procyclic forms, and becomes particularly important in bloodstream forms under thermal stress [30]. Thus, although mitochondrial peroxiredoxin is dispensable under standard growth conditions in *Leishmania* [29] available evidence suggests that mitochondrial peroxiredoxins may fulfill essential or conditionally essential functions in trypanosomes.

Consistent with this idea, mTXNPx-deficient parasites displayed a moderate but reproducible reduction in growth under standard culture conditions compared WT (Fig. 1C, supplementary table S2), suggesting that diminished mTXNPx levels compromise optimal parasite fitness even in the absence of acute stress. Under basal conditions, mTXNPx deficiency caused only modest transcriptional changes, with 20 and 36 DEGs in clones B16 and B18, respectively, including 13 shared genes. The high concordance between independently generated clones supports the biological relevance of this shared response. Most altered transcripts were downregulated, and the common DEG set was enriched in amino acid transporters and carboxypeptidases (Fig. 5), suggesting a metabolic readjustment affecting nutrient uptake and/or protein metabolism under standard culture conditions.

Changes in genes involved in DNA repair and chromatin organization, including MSH4 and bromodomain-containing proteins (Fig. 5), suggest that mTXNPx deficiency may indirectly affect nuclear genome maintenance through mitochondrial ROS/redox imbalance and/or proteostasis. This is reminiscent of yeast Tsa1, a cytosolic peroxiredoxin proposed to act as a genome guardian, since *tsa1* mutants show increased genome instability and DNA damage-related phenotypes [40]. Whether a comparable mitochondria-to-nucleus protective axis operates in *T. cruzi* remains unknown.

Although peroxiredoxins are classically described as peroxidases, studies in other trypanosomatids suggest that mitochondrial peroxiredoxins mainly contribute to mitochondrial homeostasis, proteostasis, and thermal stress adaptation rather than only protecting against oxidative stress [29,30,41,42]. In *T. cruzi*, mTXNPx overexpression confers resistance to nifurtimox in epimastigotes, a phenotype linked to its holdase activity and prevention of stress-induced protein aggregation [31]. Consistent with this model, mTXNPx-deficient parasites were more susceptible to nifurtimox (Fig. 2), supporting a protective role during drug-induced stress. We also observed induction of mTXNPx transcripts under severe thermal stress, in agreement with previous reports showing increased mTXNPx protein levels after pharmacological and thermal stress [31]. This induction, together with the reduced growth and impaired recovery of mutant parasites after heat shock (Fig. 4 A, B), supports a role for mTXNPx in thermal stress adaptation. Moreover, heat stress promoted a redistribution of mTXNPx from a tubular mitochondrial pattern to a compact localization near the kinetoplast, while MitoTracker staining indicated partial mitochondrial remodeling rather than complete collapse (Fig. 4C). Together, these findings support a model in which mTXNPx contributes to mitochondrial homeostasis and proteostasis during thermal stress, facilitating post-stress recovery.

To investigate the molecular basis of the increased thermal susceptibility of mTXNPx-deficient parasites, we compared their heat-shock transcriptomic response with that of WT parasites. We identified 492 genes that were differentially expressed after heat shock in the edited clones but did not reach the DEG threshold in WT parasites. These genes covered diverse functional categories, including proteostasis, translation, RNA metabolism, signaling, mitochondrial/redox metabolism, membrane trafficking, and surface-associated proteins (Fig. 6). This indicates that diminished mTXNPx levels are associated with broad remodeling of the cellular response to thermal stress rather than disruption of a single pathway.

Genotype × temperature interaction analysis further showed that mTXNPx deficiency modifies both the magnitude and direction of the heat-shock response (Fig. 6D). Several genes, including flagellar Ca^+²^-binding protein, amastin, and trans-sialidase, were induced in WT parasites but downregulated in both edited clones, suggesting that components of the normal adaptive response are not properly engaged. The opposite regulation of amastin is particularly interesting, as amastin transcripts are induced during temperature-driven differentiation in *Leishmania*, raising the possibility that mTXNPx-deficient *T. cruzi* parasites have an impaired ability to activate adaptive programs associated with environmental transition [43]. Other genes showed altered response magnitude, such as HSP60, whose heat-induced repression was stronger in both mutant clones. Together, these patterns indicate that mTXNPx deficiency does not simply enhance the overall response to heat stress but modifies the way in which parasites reorganize their transcriptome during thermal challenge.

Notably, a key cardiolipin biosynthesis gene was strongly repressed under heat stress in the mutant clones. Since cardiolipin is essential for mitochondrial inner membrane integrity and respiratory supercomplex stability, its repression may contribute to mitochondrial dysfunction. In *T. brucei*, impaired cardiolipin metabolism disrupts mitochondrial morphology and membrane potential and induces Hsp60 aggregation [44], resembling the defects observed in mTXNPx-deficient parasites. These findings suggest a link between mTXNPx, mitochondrial membrane homeostasis, and protein quality control during thermal stress.

Our transcriptomic data uncovers a potential mitochondria-to-nucleus retrograde axis. Thermal stress triggered the differential expression of genes governing DNA repair, chromatin remodeling, and chromosome segregation. This raises the possibility that mTXNPx-mediated redox balance may indirectly influence nuclear stress programs and chromatin architecture, which could contribute to the reduced growth recovery observed after thermal challenge. While direct assays (e.g., DNA damage accumulation or chromatin accessibility) remain necessary to fully validate functional genome instability, these signatures strongly suggest that mitochondrial redox status may impact nuclear homeostasis.

Peroxiredoxins have well-established roles in parasite virulence and persistence [45]. While cytosolic peroxiredoxins are important contributors to trypanosomatid survival [24,25,34,46], the contribution of the mitochondrial mTXNPx to *T. cruzi* infection remains less clear. Previous studies showed that mTXNPx overexpression protects parasites against host-derived nitrosative stress and enhances macrophage infectivity [24,31,34]. Consistently, mTXNPx-deficient parasites showed an approximately 50% reduction in intracellular amastigote burden without impaired initial invasion (Fig. 3A and Supplementary Fig. S1), and edited parasites displayed reduced parasite loads in intestine and heart in infected mice (Fig. 3B). Together, these results indicate that partial loss of mTXNPx compromises *T. cruzi* infectivity *in vitro* and *in vivo*. This is consistent with findings in *L. major*, where mitochondrial tryparedoxin peroxidase is required for virulence and appears to support parasite survival through its non-canonical chaperone function [29].

It is important to note that our transcriptomic analysis was conducted in epimastigotes subjected to acute thermal stress, whereas infectivity assays evaluate parasite performance within the mammalian host environment. While these datasets represent distinct biological stages, the pathways altered in mTXNPx-deficient epimastigotes-namely mitochondrial proteostasis, membrane lipid metabolism, amino acid transport, and translational remodeling-represent core stress-adaptation modules. In *T. cruzi*, successful intracellular colonization requires rapid adjustment to host-imposed stressors, including thermal shifts and nutrient limitation. The reduced infectivity observed both *in vitro* and *in vivo* supports the idea that mTXNPx contributes to parasite fitness during infection, potentially by facilitating adaptation to the stressful transitions encountered throughout the *T. cruzi* life cycle.

Taken together, the effect of mTXNPx deficiency on parasite infectivity and transcriptomic remodeling after thermal stress, as well as stress-dependent relocalization suggests that mTXNPx is not only an antioxidant scavenger but may act as central component of the parasite’s stress response.

The multifaceted impact of mTXNPx deficiency may reflect its functional versatility within the parasite, including not only its canonical peroxidase activity but also its chaperone function and a potential role in redox signaling and the modulation of gene expression during stress adaptation. This hypothesis aligns with the emerging paradigm of mitochondrial peroxiredoxins acting as moonlighting “redox relay hubs”, a phenomenon recently documented for PfPrx1m in *Plasmodium falciparum* [47]. Further investigation is required to elucidate the interplay between the redox-dependent and redox-independent functions of mTXNPx and their relative contributions to parasite fitness.

Together with evidence from other trypanosomatids, our results support an emerging model in which mitochondrial peroxiredoxins act beyond direct peroxide detoxification, coordinating mitochondrial function, proteostasis, stress adaptation, and infectivity.

## 4. Materials and methods

### 4.1 Parasites and cell culture

*T. cruzi* Dm28c strain epimastigotes were cultured in LIT supplemented with 10% heat-inactivated fetal bovine serum. Cell-derived trypomastigotes were obtained from monolayers of Vero (ATCC CCL-81) cells infected with late exponential phase epimastigotes (180-200 x 10 ^6^/mL). Vero cells were grown in DMEM supplemented with 10% SBF and penicillin/streptomycin in a 5% CO_2_ atmosphere.

### 4.2 CRISPR-Cas9-mediated disruption of *mTXNPx*

For disruption of the *mTXNPx* gene, two single guide RNAs (sgRNA_358 and sgRNA_364) were designed using the Eukaryotic Pathogen CRISPR guide RNA/DNA Design Tool [48], adjacent to the SaCas9 PAM motif (NNGRRT). Both sgRNAs had a perfect match on the *T. cruzi* genome and no predicted off-target sequences. All sgRNAs were transcribed *in vitro* using the same protocol. The template for *in vitro* transcription was generated by PCR using specific forward primers containing the sgRNA sequence and the T7 RNA polymerase promoter, along with a generic SaCas9 reverse scaffold primer (see Supplementary Table S1). PCR reactions were performed using Mango Mix Taq polymerase, 3 µM sgRNA-specific forward primer, 1.8 µM SaCas9_Scaffold_R primer, and 2 ng of the scaffold template DNA. The sgRNAs were synthesized *in vitro* using the T7 MEGAscript Kit (Invitrogen) and then purified using phenol-chloroform extraction.

DNA donor cassettes were designed to promote homologous directed repair (HDR) and replace the *mTXNPx* coding sequence with puromycin and blasticidin-resistance cassettes. Briefly, donor DNA containing blasticidin deaminase was PCR-amplified from a pGEM-T-bsd plasmid using forward and reverse ultramers with 100 bp of homology to the 5′ and 3′ untranslated regions (UTRs) of *mTXNPx* (C4B63_149g19), respectively. The donor cassette containing the puromycin acetyltransferase gene was generated by PCR using primers with 35 bp of 5′ and 3′ UTR homology from a plasmid carrying the *pac* gene. PCR reactions for DNA donors were performed using Phusion DNA polymerase in GC buffer and amplification products were purified by ethanol precipitation

### 4.3 Single cell deposition

Clonal populations were generated by single-cell deposition using a BD FACSAria™ Fusion cell sorter equipped with an automated cell deposition unit. Briefly, parasites were gated based on FSC/SSC parameters, doublets were excluded, and single events from the population of interest were sorted into 96-well plates containing complete culture medium. Plates were incubated under standard conditions and monitored until clonal outgrowth was detected.

### 4.4 Production and purification of recombinant SaCas9

Recombinant *Staphylococcus aureus* Cas9 (SaCas9) was produced in *Escherichia coli* Rosetta cells transformed with a plasmid encoding His-tagged SaCas9 and carrying ampicillin and chloramphenicol resistance genes. A bacterial preculture was grown overnight at 37 °C in Terrific Broth (TB) medium supplemented with 50 µg/mL ampicillin and 50 µg/mL chloramphenicol. The preculture was then transferred into 1 L of fresh TB medium and incubated at 37 °C until the optical density at 600 nm (OD_600_) reached 0.6–0.8. Protein expression was induced with 0.2 mM isopropyl β-D-1-thiogalactopyranoside (IPTG), and the culture was incubated overnight at 18 °C with shaking.

Cells were harvested by centrifugation and resuspended in lysis buffer (20 mM Tris-HCl pH 8.0, 500 mM NaCl, 5 mM imidazole) supplemented with SIGMAFAST™ protease inhibitor cocktail (Sigma-Aldrich). DNase I, RNase A, and lysozyme were added, and the suspension was incubated for 30 minutes at 4 °C. Lysis was completed by sonication (6 cycles of 1 minute each), and the lysate was clarified by centrifugation at 12,000 × g for 15 minutes at 4 °C.

The supernatant was used to purify SaCas9 by immobilized metal affinity chromatography (IMAC) using a HiTrap Chelating HP column (GE Healthcare) and a fast protein liquid chromatography (FPLC) system (ÄKTA Start). Protein elution was monitored by absorbance at 280 nm. Eluted fractions were pooled and concentrated using an Amicon® Ultra-2 mL centrifugal filter unit with a 10 kDa molecular weight cut-off, and sterile filtered through a 0.2 µm membrane. Protein concentration was determined, and purified SaCas9 was stored at −80 °C until use.

### 4.5 Thermal and pharmacological stress

For thermal stress assays, 30 x 10 ^6^/ mL epimastigotes were incubated in liver infusion tryptose (LIT) medium at either 28 °C or 42 °C for 90 min. After heat treatment, parasites were centrifuged and resuspended in 1 mL of fresh LIT medium. Cells were then seeded into 96-well plates at a final density of 3–5 × 10⁶ cells/mL. Susceptibility to nifurtimox was assessed by growth curve analysis of WT and *mTXNPx*⁺/⁻ clones cultured in LIT medium in the presence of 7 µM nifurtimox or vehicle alone (LIT control). In both cases, parasite growth was monitored daily by measuring optical density at 600 nm (OD_600_) using a microplate reader.

Parasite viability was estimated by calculating the area under the growth curve (AUC) for each condition and expressed relative to the 28 °C control.

### 4.6 Transcriptomic analysis

Exponentially growing epimastigotes from the *mTXNPx*^+^/^-^ clones B16 and B18 and from wild-type (WT) parasites were adjusted to a density of 30 × 10^6^ parasites/mL and incubated in culture medium for 90 min at either 28 °C (control condition) or 42 °C (heat-shock condition). After treatment, parasites were collected by centrifugation, and total RNA was purified using the Direct-zol RNA Miniprep Kit (Zymo Research). Two biological replicates, derived from independent cultures, were analyzed for the WT line. Three biological samples were analyzed for the *mTXNPx*⁺/⁻ group: two independent cultures of clone B16 and one culture of clone B18.

Library preparation and sequencing were performed at Macrogen Inc. (Seoul, South Korea). For library preparation, the Illumina TruSeq Stranded mRNA kit was used to enrich mRNA using (T)n oligonucleotides attached to magnetic beads. The libraries were subsequently sequenced on a NovaSeq 6000 platform (Illumina) using a 100 bp paired-end sequencing strategy. Raw reads were processed with Cutadapt [49] v2.7 to trim low-quality nucleotides (--quality-cutoff 33), clip the adapter sequence, poly-A tails, and remove N bases. The resulting reads with less than 90 bp were discarded (--minimum-length=90). Trimmed reads were checked for per-base quality using FastQC v0.11.9. Cleaned reads were then analyzed using the Dm28c T2T reference genome (NCBI BioProject PRJNA1173111). Salmon [50] v1.5.1 was used to estimate transcript levels, and statistical analysis of differential expression of mRNAs was tested with DESeq2 [51] v1.38.3. The expression of each transcript was quantified in transcripts per million (TPM) units. Consistency between replicates was assessed with Pearson correlation and principal component analysis. Genes were considered differentially expressed when they were statistically significant (Padj < 0.01 or Padj < 0.001) and had a fold change in transcript abundance of at least two (| log2FC| > 1). padj < 0.01 was used when comparing mutants with wild-type parasites (B16 vs WT and B18 vs WT at 28 °C; B16 vs WT and B18 vs WT at 42 °C). While Padj < 0.001 was used when comparing different temperatures (B16 at 28 °C vs B16 at 42 °C; B18 at 28 °C vs B18 at 42 °C; WT at 28 °C vs WT at 42 °C).

### Genotype-by-temperature interaction analysis

To explore genotype dependent transcriptional responses to heat stress, TPM values were log2-transformed as log2(TPM + 1). For each gene, a linear model including genotype, temperature, and their interaction was fitted using WT and B18 samples, with WT and 28 °C as reference conditions. The genotype by temperature interaction was defined as the difference between the temperature response in B18 and that in WT parasites [(B18_42 °C − B18_28 °C) − (WT_42 °C − WT_28 °C)]. P values for the interaction term were adjusted for multiple testing using the Benjamini–Hochberg method. B16, for which only one sample per temperature was available, was not included in statistical inference but was used to assess concordance of the transcriptional response. Because no genes passing the expression filter reached an adjusted P value <0.05, the interaction analysis was considered exploratory.

The raw RNA-seq data generated in this study have been deposited in the NCBI Sequence Read Archive (SRA) under BioProject accession number PRJNA1573208.

### 4.7 Western blot and indirect immunofluorescence assays

Antibodies against mTXNPx (raised in mice and rabbits) and SODA (raised in rabbits) were generated in-house at the Host-Pathogen Interactions Laboratory, Institut Pasteur de Montevideo, Uruguay.

For western blot, lysates were obtained by washing and resuspending parasites in 100 μL of Lysis buffer (40 mM Tris base, 7 M Urea, 2 M thiourea, 4% CHAPS, 1 mM PMSF). After 30 min incubation, extracts were centrifuged at 12000 g for 10 minutes. Proteins were resolved by SDS–PAGE in a 12% polyacrylamide gel under reducing conditions and electrotransferred to Amersham Hybond ECL Nitrocellulose membranes (GE Healthcare). Membranes were blocked with 5% skimmed milk and 0,1% Tween 20 in PBS for 1 hour at room temperature. After 2 washes with washing buffer (PBS 0,1% tween), blots were incubated with rabbit anti-mTXNPx diluted 1:2000, or mouse anti-tubulin (Sigma, T5168) diluted 1:30000 in PBS 1% BSA 0,1% Tween, for 1-2 hours at room temperature. Reactive proteins were visualized by incubation with secondary antibodies anti rabbit/mouse IRE-Dye 800 and/or 680 (LI-COR Biosciences) diluted 1:15 000 and visualized using an infra-red analyser (Odyssey, LI-COR Biosciences).

For immunofluorescence assays, epimastigotes were fixed with 4% paraformaldehyde (PFA) in phosphate-buffered saline (PBS) for 1 h at room temperature and washed three times with PBS. 2 × 10⁶ parasites were seeded onto poly-L-lysine–coated glass slides and permeabilized with 0.5% Triton X-100 for 5 min. Free aldehyde groups were quenched by incubation with 50 mM ammonium chloride (NH4Cl) for 10 min.

Cells were blocked with 2% bovine serum albumin (BSA) in PBS containing 0.1% Tween-20 (PBS-T) for 30 min at room temperature and then incubated for 1 h with primary antibodies diluted in blocking solution: mouse anti-mTXNPx (1:200) and rabbit anti SODA (1:200). After three washes with PBS-T, slides were incubated for 1 h with the appropriate fluorophore-conjugated secondary antibodies (1:1000). Nuclear DNA was stained with DAPI (10 µg/mL in PBS) for 10 min. Coverslips were mounted using ProLong™ mounting medium (Thermo Fisher Scientific). Images were acquired with a Zeiss LSM 800 confocal microscope and processed using Fiji/ImageJ software[52].

### Mitochondrial morphology in live parasites

To assess mitochondrial morphology in live parasites, parasites were first incubated at either 28 °C or 42 °C for 30 min. Mitochondria were then labeled by incubating the parasites for an additional 30 min with 50 nM MitoTracker Deep Red FM diluted in LIT medium, maintaining the corresponding incubation temperatures. Following staining, parasites were washed twice with pre-warmed 1× PBS and placed in live-cell imaging dishes that had been pre-coated with poly-L-lysine. Images were acquired using a Zeiss LSM 880 confocal microscope with a 63× Plan-Apochromat oil-immersion objective (NA 1.4). Far-red fluorescence and brightfield images were collected as z-stacks using identical acquisition settings for all experimental conditions. Image stacks were processed in Fiji (version 1.54g) and maximum-intensity projections were generated. Representative images were selected and assembled into final figures using Inkscape.

### 4.8 *In vitro* infection assays

For Vero cell infection assays, semi-confluent Vero cell monolayers grown on coverslips in 24-well plates were infected with cell-derived trypomastigotes from WT or edited parasite lines at a multiplicity of infection (MOI) of 1 parasite per host cell. Parasites were allowed to interact with the cells for 18–20 h at 37 °C. The monolayers were then washed three times with PBS to remove extracellular parasites and incubated for an additional 24 h.

Cells were subsequently washed with PBS, fixed with absolute ethanol for 5 min, and stained with 10 µg/ mL DAPI (Sigma-Aldrich) for 5 min. Coverslips were mounted on microscope slides and visualized using an Olympus IX81 epifluorescence microscope. Images were analyzed using the open-source image analysis software Icy [53].

### 4.9 *In vivo* infection and parasitemia assessment

Eight-to twelve-week-old female BALB/C mice (n = 5 per group) were injected intraperitoneally with 500,000 trypomastigotes from WT, clone 5, and B18 *mTXNPx*^+^/^-^ lines in DMEM 1% SBF. Parasitemia was monitored for one month by collecting a submandibular blood drop every 2–3 days and performing blood trypomastigote count (Neubauer chamber, 400× magnification). After euthanasia, heart and intestine samples were collected to assess parasitic burden using qPCR. Genomic DNA was extracted from homogenized intestine and heart tissues using the Quick-DNA Microprep Kit (Zymo Research). DNA was diluted to 50 ng/µL, and qPCR was performed in triplicate using 100 ng of template DNA on a QuantStudio 3 system (Thermo Fisher Scientific). Amplification of *T. cruzi* was carried out using primers targeting satellite DNA *Tc*TCZ [36], while mouse GAPDH was used as an internal control (Supplementary Table S1). DNA from *T. cruzi* epimastigotes was included as a positive control. Parasite load was calculated using ΔCt, where ΔCt corresponds to the difference between Ct values of *T. cruzi* (*Tc*TCZ) and GAPDH. qPCR cycling conditions were as follows: an initial denaturation step at 95 °C for 10 minutes, followed by 40 cycles of denaturation at 95 °C for 15 seconds and annealing/extension at 60 °C for 30 seconds. A melting curve analysis was performed at the end of the run to confirm amplification specificity.

Infectivity assays in mice were carried out in strict accordance with the guidelines and recommendations from Comisión Honoraria de Experimentación Animal de la Universidad de la República. The protocol was approved by the Ethics Committee on Use of Animals of Facultad de Medicina, Universidad de la República (Protocol Number: 1161). All procedures were performed with efforts to minimize suffering.

## Acknowledgments.

We thank Dr. Andrés Cabrera for his support with the *in vivo* experiments, Dr. Gonzalo Greif for valuable discussions regarding the Dm28c genome, Dr. Horacio Botti for insightful discussions of the results, and Dr. Dolores Piñeyro for her critical reading of the manuscript and helpful suggestions.

## Supporting information

**Supplementary Figure S1. Parasitemia in WT and *mTXNPx*⁺/⁻ infected mice.**

BALB/c mice were inoculated intraperitoneally with 5 × 10⁵ trypomastigotes of wild-type (WT) *Trypanosoma cruzi* or *mTXNPx*⁺/⁻ clones (Cl5 and ClB18). Parasitemia was monitored as described in the Materials and Methods. (A) Bloodstream parasitemia over time, expressed as trypomastigotes per mL of blood (×10⁵). (B) Area under the parasitemia curve (AUC) for each group. Data are presented as mean ± SEM (n = 5 mice per group).

**Supplementary Figure S2. Immunolocalization of SODA in control and stressed epimastigotes.** Epimastigotes were incubated at 28°C (control) or 42°C (heat stress) for 90 min and labeled with an anti-SODA antibody (gray). Nuclear and kinetoplast DNA were stained with DAPI (cyan). Scale bars: 5 µm.

**Supplementary Table S1.** Sequences of the primers used in this study.

**Supplementary Table S2. Growth rates in basal conditions for each line.** Growth rate constants were determined by nonlinear regression fitting to an exponential growth with log model in GraphPad Prism. Values represent mean ± SD from independent experiments. Statistical significance was assessed by one-way ANOVA. * Indicates p <0,01

**Supplementary Table S3.** Differentially expressed genes identified in *mTXNPx*⁺/⁻ clones B16 and B18 relative to wild-type parasites after heat shock at 42 °C, grouped according to functional category.

**Supplementary Table S4.** List of the 492 genes that were significantly differentially expressed in *mTXNPx*⁺/⁻ clones, but not in WT parasites, in response to heat shock.

**Supplementary Table S5**. List of differentially expressed genes at 42°C comparing each mTXNPx-deficient clone with the WT line

